# CXCL10-Mediated Ion Transport: A Key Regulator of T Cell Immunity in *Mycobacterium tuberculosis* Infection

**DOI:** 10.64898/2026.12.02.769074

**Authors:** Samadrita Ojha, Indranil Halder, Gandhari Basu, Arman Haque, Samsiddhi Bhattacharjee, Bhaswati Pandit

## Abstract

Chemokines orchestrate the immune response against *Mycobacterium tuberculosis* infection. CXCL10, an IFNγ-inducible chemokine, is markedly elevated in patients with active tuberculosis (TB), but its molecular mechanisms of actions on T cells beyond chemotaxis remain poorly understood.

To investigate the transcriptional effects of CXCL10 in T cells, a time-series transcriptome study was conducted on CXCL10-treated Jurkat cells. We analyzed significant DEGs (|logFC| ≥ 1, FDR ≤ 0.05) using STEM and WGCNA. STEM identified a sustained upregulated gene profile enriched in metal ion transport pathways, while WGCNA revealed gene modules positively correlated with 2–6h of CXCL10 treatment that were enriched for T-cell activation and ion transport. Functional assays confirmed CXCL10-mediated upregulation of intracellular calcium and sodium levels in Jurkat cells. Primary T cells isolated from active TB patients showed concordant ion transport signature. Together, these results identify CXCL10 signaling as a regulator of T-cell activation and ion homeostasis in active TB.

## 1. Introduction

The host immune response to *Mycobacterium tuberculosis* (Mtb) infection is complex, requiring a coordinated interplay between innate and adaptive immune mechanisms [1][2]. Upon infection, host immune cells detect M.tb and trigger a cascade of signaling events that lead to the release of pro-inflammatory cytokines and chemokines, which are critical for both pathogen clearance and immune regulation [3].

Among the various cytokines and chemokines upregulated during tuberculosis (TB) infection, C-X-C motif chemokine ligand 10 (CXCL10), was identified through multiple studies, including a previous study from our group as one of the most consistently elevated chemokine in active TB patients [4][5]. It has been detected not only in blood or plasma but also in other biofluids such as bronchoalveolar lavage fluid, sputum, and urine of TB patients [6][7]. This widespread expression highlights CXCL10 as a promising biomarker for TB diagnosis and disease progression [8][9][10]. Beyond TB, CXCL10 is known to be dysregulated in various viral infections, autoimmune disorders, inflammatory conditions as well as various types of cancer, suggesting a broader role in immune homeostasis and dysregulation [11][12][13][14][15][16].

CXCL10 is a disease-dependent immunomodulator that may drive disease progression or provide protective effects. It binds to the CXCR3 receptor expressed predominantly on activated T cells, natural killer (NK) cells, and other immune effectors, mediating chemotaxis, cellular activation, and modulation of immune responses [17][18]. In B16F10 melanoma, host-derived CXCL10 stimulates angiogenesis and tumor growth [19], whereas tumor-intrinsic CXCL10 increases the effectiveness of immunotherapy by attracting and activating T lymphocytes, which is associated with better survival [20]. In vascular biology, endothelial permeability and vascular leakage are increased by TNFα-induced CXCL10 release from pericytes, which affects drug delivery. A recent study on SARS-CoV-2 highlighted CXCL10’s protective function during viral infection by demonstrating its ability to control lung lymphocyte infiltration and prevent mortality [21]. It is a viable therapeutic target in inflammatory, infectious, and cancerous disorders. T cell subsets coordinate adaptive and innate immunity against *M. tuberculosis* by producing IFN-γ, exerting cytotoxic effects, and maintaining granuloma integrity [22]. CXCL10 is therefore likely to contribute to host defence against *M. tuberculosis* by guiding T-cell migration and regulating immune responses.

Despite its established role as a chemoattractant, the precise signaling pathways it induces and its role in T-cell-mediated immune defense during TB infection remain incompletely understood. In this study, we investigate the role of CXCL10 in T cells in the context of TB, using transcriptomic profiling of CXCL10 stimulated CD4+ T cell line, Jurkat E6.1, as a model system. Time-course transcriptomics approach was undertaken to capture dynamic gene expression changes in T cells, helping in the identification of key regulatory genes and pathways over the course of treatment. A key novel finding of this study is that CXCL10 drives a coordinated transcriptional program that not only induces T-cell activation but also regulates ion transport, highlighting a previously unrecognized role for CXCL10 in linking T-cell activation to ionic homeostasis. These observations were validated by performing calcium and sodium flux assays, which demonstrated that CXCL10 significantly enhances ion flux in T cells. The findings provide new insights into the molecular mechanisms of CXCL10 in regulation of T-cell immunity.

## 2. Materials And Methods

### 2.1. Cells and Cell Culture

Jurkat E6.1 cells, purchased from ATCC (TIB-152) were cultured in RPMI 1640 medium (Gibco, ATCC modification) supplemented with 10% FBS (Gibco, USA) and 1% penicillin–streptomycin at 37°C in a humidified incubator with 5% CO_2_.

### 2.2. Flow Cytometry

Jurkat T cells were seeded at a density of 1 × 10^6^ cells per well in 2mL of complete RPMI-1640 medium in 6-well plates. Cells were stimulated with CD3/CD28 magnetic T cell activator beads (Thermo Fisher Scientific) at bead-to-cell ratio of 1:1. All stimulations were carried out for 24hours at 37°C in a humidified incubator with 5% CO_2_. After 24 hours, magnetic beads were removed as per the manufacturer’s protocol. Cells were harvested, washed twice with cold PBS, and resuspended in 100µL of staining buffer (1×10^6^ per condition). For surface marker analysis, cells were incubated with 5µL each of fluorochrome-conjugated monoclonal antibodies against human CD69, CD25, and CXCR3 (BD Biosciences) for 15 minutes in the dark at room temperature. Following staining, cells were washed twice with cold staining buffer and finally resuspended in 500µL of the same buffer. Flow cytometric analysis was performed using BD FACSAria Fusion Cell Sorter and data was analysed using FlowJo v10.10.1. All treatments were performed in triplicate.

### 2.3. CXCL10 treatment

Jurkat T cells were seeded at a density of 1×10^6^ cells/mL in 2mL of complete RPMI-1640 medium per well in 6-well plates. Cells were treated with recombinant human CXCL10 (100ng/mL; R&D Systems) for various time points: 30 minutes, 2 hours, 6 hours, 12 hours, 24 hours, 48 hours, and 72 hours, to capture both early and sustained transcriptional responses to CXCL10 stimulation. The CXCL10 dose was selected based on previous reports [23], [24] and on preliminary dose-optimization experiments [data not shown]. Untreated cells served as controls. All treatments were performed in biological triplicates.

### 2.4. Isolation of human peripheral blood mononuclear cells (PBMC) and T lymphocytes

The study was conducted after obtaining approval from the Institutional Ethics Committees of National Institute of Biomedical Genomics, Kalyani, and written informed consent was obtained from all participants prior to enrolment. All individuals (≥18 years) with active pulmonary tuberculosis and controls were recruited from Kalyani, West Bengal.

Cases (n = 10) recruited were treatment-naïve, HIV-negative individuals diagnosed with active tuberculosis (TB), exhibiting clinical symptoms, confirmed by positive sputum smear for acid-fast bacilli (AFB) and CBNAAT (GeneXpert) results. Community controls (n=10) were HIV-negative individuals with no clinical symptoms, negative AFB smear, and no history of active TB.

10 ml of peripheral blood (PB) samples were collected in EDTA-coated tubes from all study participants. Peripheral blood mononuclear cells (PBMCs) were isolated by density gradient centrifugation using HiSep™ LSM 1077 (HiMedia). CD3^+^ T lymphocytes were then enriched from PBMCs via negative selection using the Pan T Cell Isolation Kit (Miltenyi Biotec), according to the manufacturer’s instructions.

### 2.5. RNA isolation, quantification and sequencing

Total RNA was extracted from all cell line and human T cell samples using the RNeasy Mini Kit (Qiagen), following the manufacturer’s instructions. RNA quality and concentration were initially assessed using a Qubit fluorometer, followed by integrity analysis on the Agilent 4200 TapeStation (Agilent Technologies, Palo Alto, CA, USA). RNA-seq libraries were prepared using the TruSeq RNA Library Prep Kit v2 (Illumina). Briefly, ribosomal RNA (rRNA) was depleted using the Ribo-Zero method. The remaining RNA was then fragmented and reverse transcribed into cDNA. The resulting cDNA underwent end repair, adapter ligation, and PCR amplification. Final libraries were size-selected and quality-checked for fragment distribution and concentration using the Qubit system. Sequencing was performed on the Illumina NovaSeq 6000 platform, generating 100 bp paired-end reads.

### 2.6. Analysis of RNA-seq data: Identification of differentially expressed genes (DEGs)

The quality of the raw sequencing data was first assessed using FASTQC. Low-quality bases and adapter sequences were subsequently removed using TRIMMOMATIC (Bolger, Lohse, and Usadel, 2014), with a minimum PHRED quality score threshold of 30 and a minimum read length cutoff of 50 base pairs. The resulting high-quality reads were aligned to the Human reference transcriptome (GRCh38.p14) using HISAT2 (v2.2.1) [25] to generate SAM files. Samtools – 1.19.2 [26] was used to convert SAM files into BAM format and to sort the resulting BAM files. Gene-level read counts were extracted from the BAM files using featureCounts [27]. Differential gene expression analysis was performed using the DESeq2 package in R (version 4.1.1), comparing each treatment time point (30 min, 2 h, 6 h, 12h, 24 h, 48h, and 72h) to the control (0h). Genes with an FDR adjusted p-value ≤ 0.05 and |log_2_ fold change| ≥ 1 were considered significantly differentially expressed.

### 2.7. Time course analysis of RNA-Seq gene expression Data

To capture distinct temporal patterns of gene expression in response to CXCL10 stimulation, Short Time-series Expression Miner (STEM) software (version 1.3.13) was used to analyze the time-course RNA-seq data [28]. Gene expression values from 0h, 30min, 2h, 6h, 12h, 24h, 48h, and 72h were log_2_-transformed relative to the expression level at 0h. The maximum number of model profiles was set to 20, and the maximum unit change between time points was limited to 1. Genes showing less than a 1-unit change across the time course were excluded from the analysis. Each gene was assigned to the most representative expression profile based on correlation, and statistically significant profiles (FDR adjusted p-value ≤ 0.05) were highlighted in different color. Profiles with similar temporal trends were grouped together for downstream interpretation.

### 2.8. Co-expression network establishment by weighted gene co-expression network analysis (WGCNA)

Weighted gene co-expression network analysis (WGCNA) was performed using the WGCNA R package (version 1.70) [29] based on the expression profiles of common differentially expressed genes (DEGs) across all time points. An unsigned co-expression network was constructed using the blockwiseModules function with a soft-thresholding power of 12, minimum module size of 30, and merge cut height of 0.25. Hub genes within each module were defined as the top 10 genes ranked by module eigengene-based connectivity (kME). Gene–gene interaction networks were visualized in Cytoscape (version 3.9.0) [30], incorporating hub genes and their associated genes with kME ranking in the top 30 and an edge weight > 0.10.

### 2.9. Functional validation of significant modules

To identify key biological processes and pathways associated with both STEM profiles and WGCNA modules, functional gene set enrichment analysis (GSEA) was performed using the ClusterProfiler R package (v4.2.1). Gene Ontology (GO) terms were used as annotation sources. Enriched gene sets with a normalized enrichment score (NES) ≥ 1.5 and a false discovery rate-adjusted Q-value < 0.1 were considered statistically significant. The top enriched pathways were visualized using bar plots generated with the ggplot2 package in R.

### 2.10. Validation of gene expression by qRT-PCR

To validate the RNA-seq data, we have selected 7 genes related to ion transport function. An independent set of Jurkat cell was treated with recombinant human CXCL10 (100ng/mL; R&D Systems) for all 7 time points: 30 minutes, 2 hours, 6 hours, 12 hours, 24 hours, 48 hours, and 72 hours. In order to prevent CXCR3 signaling, cells were also pre-incubated with AMG487 (1-5 µM) for one hour, followed by CXCL10 (100 ng/mL) stimulation for 6 hours. Total RNA was extracted using RNAiso Plus (Takara Bio) and reversely transcribed to cDNA using Verso cDNA Synthesis Kit (Thermo Scientific). RT-qPCR was carried out with a real-time thermocycler (QuantStudio 5 real-time PCR system, Applied Biosystems, Thermo Scientific) using the PowerUp SYBR Green Master Mix (Applied Biosystems, Thermo Scientific, USA) following the instruction manual. All reactions were performed in triplicate. The standard method of 2^−ΔΔCT^ was used to calculate the relative expression level of target mRNAs. The β-actin gene was used as housekeeping gene to normalize the fold changes in expression.

### 2.11. Immunophenotyping of T cell markers

Jurkat E6.1 T cells (1×10^6^ cells/ml) were treated with CXCL10 (100ng/ml; R&D Systems) for multiple time points ranging from 30 min to 72 h post-treatment (as mentioned in section 2.3), alongside untreated controls. Cells were harvested after certein time durations and washed with PBS, cells were stained with CD69 (BV487), CCR7 (PE-Cy7), LAG3 (BV421), PD-1 (PE), and 7AAD (PerCP), in brilliant stain buffer (BD Biosciences). Immunophenotyping was done by spectral flow cytometry on a BD FACSDiscover™ S8 instrument (BD Biosciences). The single fluorochrome-stained cells, for each fluorochrome, was used as compensation controls to allow for spectral unmixing. Raw data was analysed using FlowJo v10.10.1 (BD Biosciences) software.

### 2.12. Intracellular Ca^+2^ and Na^+^ Flux Assay

Jurkat E6.1 T cells (1 × 10^6^ cells/mL) were treated with recombinant human CXCL10 (100 ng/mL) for 2, 6, and 12 hours. To evaluate the involvement of CXCR3 signaling, parallel cultures were co-treated with the CXCR3 antagonist AMG487 (1µM) for the corresponding time points. Following treatment, cells were harvested and stained with either 1 µM Fluo-4 AM(Invitrogen™) for intracellular calcium detection or 10 µM SBFI-AM (MedChemExpress) for intracellular sodium detection in HBSS containing 20 mM HEPES (pH 7.4). Cells were incubated for 30 (for calcium flux) –45 (for sodium flux) min at 37°C in the dark, washed with HBSS and allowed to de-esterify for 15–20 min at room temperature. Dye-loaded cells were transferred to a white walled, clear-bottom 96-well plate and fluorescence measurement was taken. Fluo-4 fluorescence was recorded at Ex/Em 494/512 nm, whereas SBFI-AM fluorescence was measured at Ex/EM 380/505 nm using a Tecan multimode microplate reader (Infinite® 200 PRO). Fluorescence intensity was normalized to unstained cells and fold change calculation was done in comparison with the untreated control. Statistical significance between untreated and treated groups was determined using Students t-test.

### 2.13. Comparison with independent transcriptomic datasets

Public RNA-seq datasets GSE192679 (CXCL10-stimulated primary CD8^+^ T cells) and GSE161829 (memory CD4^+^ T cells from active TB patients and controls) were analysed using DESeq2 (adjusted p < 0.05). Transcriptional concordance with the Jurkat time course was assessed using RRHO2, with genes ranked by signed −log_10_ (p) and matched by Ensembl IDs. Directional concordance was evaluated using the Wilcoxon rank-sum test comparing Jurkat log_2_ fold changes between upregulated and downregulated gene sets in each comparator dataset.

## 3. Results

### 3.1. Time-Course Transcriptomic Profiling of CXCL10-Treated Naïve Jurkat T Cells

We activated Jurkat T cells with CD3/CD28 beads and observed a marked induction of the activation markers CD69 and CD25, but the level of CXCR3 expression was significantly reduced. Considering this inverse regulation, we selected naive Jurkat T cells with high baseline CXCR3 expression for subsequent experiments (Supplementary Fig 1). To investigate the global changes in mRNA expression induced by CXCL10 treatment in Jurkat T cells, a time-course transcriptome analysis was performed across seven different time points. cDNA libraries were generated and paired end bulk RNA-sequencing was performed. Summary statistics of total reads, aligned reads, and percentage of assigned reads for each sample are provided in Supplementary file 1. Principal Component Analysis (PCA) was conducted using normalized gene expression values to evaluate inter-group differences and intra-group replicability. The PCA plot revealed that the biological replicates clustered together (Figure 1A), demonstrating the robustness and reliability of the data. Principal Component 1 (PC1) and Principal Component 2 (PC2) accounted for 46% and 31% of the total variance, respectively.

**Figure 1:**
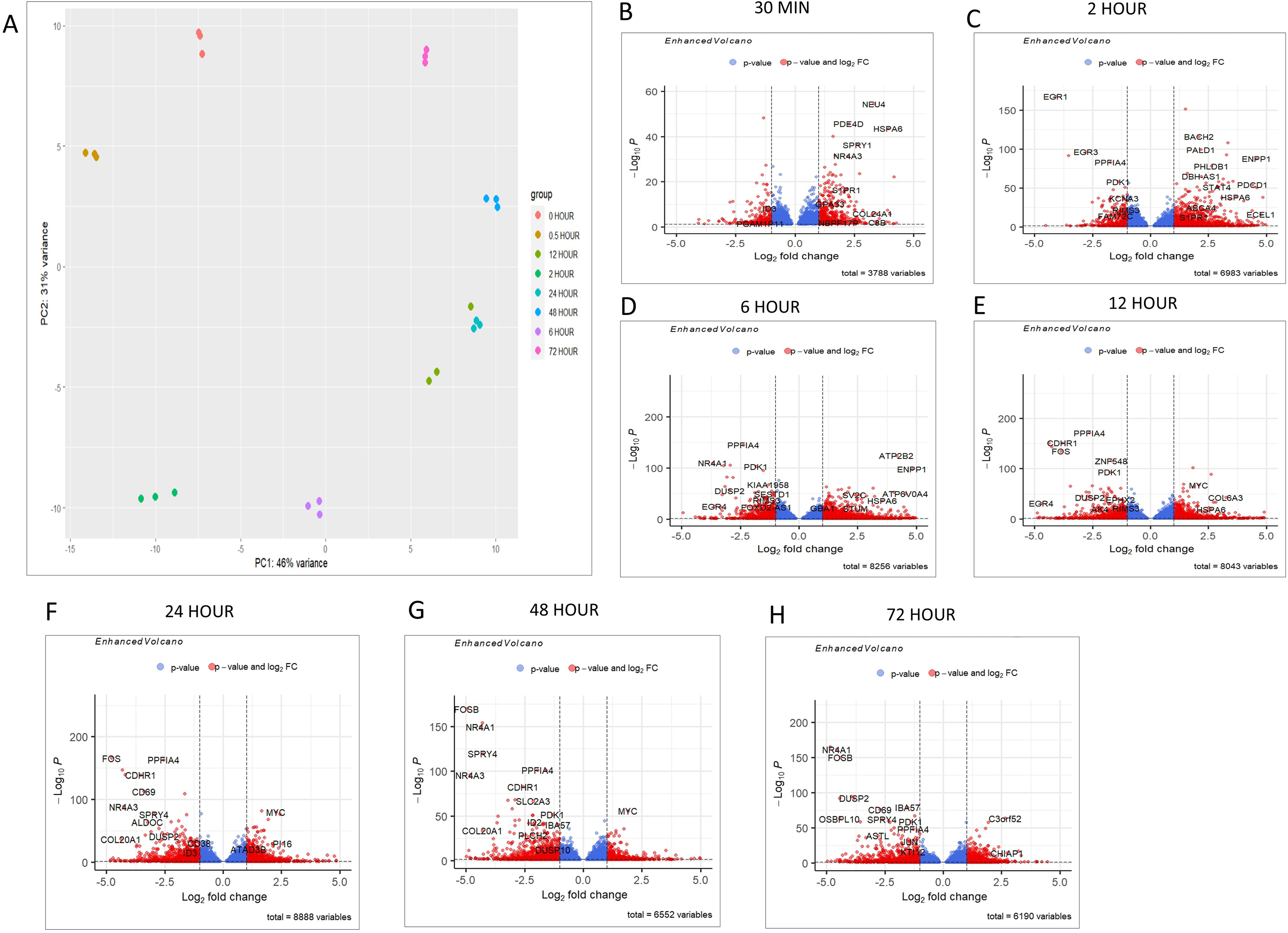
Overview of time-course transcriptome analysis across all groups. (A) Principal Component Analysis (PCA) of all samples, based on DESeq2-normalized counts, showing global transcriptomic variation over time. (B–H) Volcano plots depicting differentially expressed genes (DEGs) at each time point compared to the control group (0 h). Upregulated and downregulated genes are highlighted based on fold change and statistical significance

Differentially expressed genes (DEGs) were identified at each time point by comparing treated samples to the untreated control (0 h) (FDR adjusted p-value ≤ 0.05, |log_2_ fold change| ≥ 1). At 30 minutes post-treatment, 551 genes were upregulated and 343 were downregulated. At 2 hours, 1,239 upregulated and 434 downregulated genes were detected. At 6 hours, 1,460 genes were upregulated and 669 downregulated. By 12 hours, 919 genes were upregulated and 1,051 were downregulated. At 24 hours, 875 genes were upregulated and 1,356 downregulated. At 48 hours, 498 upregulated and 1,195 downregulated genes were observed. Finally, at 72 hours, 698 genes were upregulated and 469 were downregulated (Figures 1B-1H). Overall, the number of differentially expressed genes peaked at 6 hours with major upregulation, then shifted to dominating downregulation from 12 to 48 hours, with a rise again by 72 hours.

### 3.2. STEM Analysis Reveals Dynamic Gene Expression Patterns Upon CXCL10 Treatment

A total of 3,764 common genes were selected for STEM analysis, representing all genes that showed significant differential expression (FDR adjusted p-value ≤ 0.05, |log_2_ fold change| ≥ 1) at least at one of the seven treatment time points, to exhibit dynamic expression changes across all eight time points following CXCL10 treatment in Jurkat T cells. These genes were grouped into 20 distinct temporal expression profiles, of which 7 profiles were statistically significant (p < 0.05). Each profile represents a unique pattern of gene expression over the time course (Fig 2A). Notably, genes in profile #19 displayed a gradual and sustained upregulation from 0h to 72h, suggesting progressive activation. In contrast, profile #0 included genes that were progressively downregulated over time. Genes in profile #16 showed a sharp increase in expression at 30min, which was maintained up to 24h, followed by a gradual decline toward 72h. Meanwhile, profile #1 captured genes that initially downregulated during the early phase post stimulation and then returned to baseline levels at later stages, suggesting a transient suppression.

**Figure 2.**
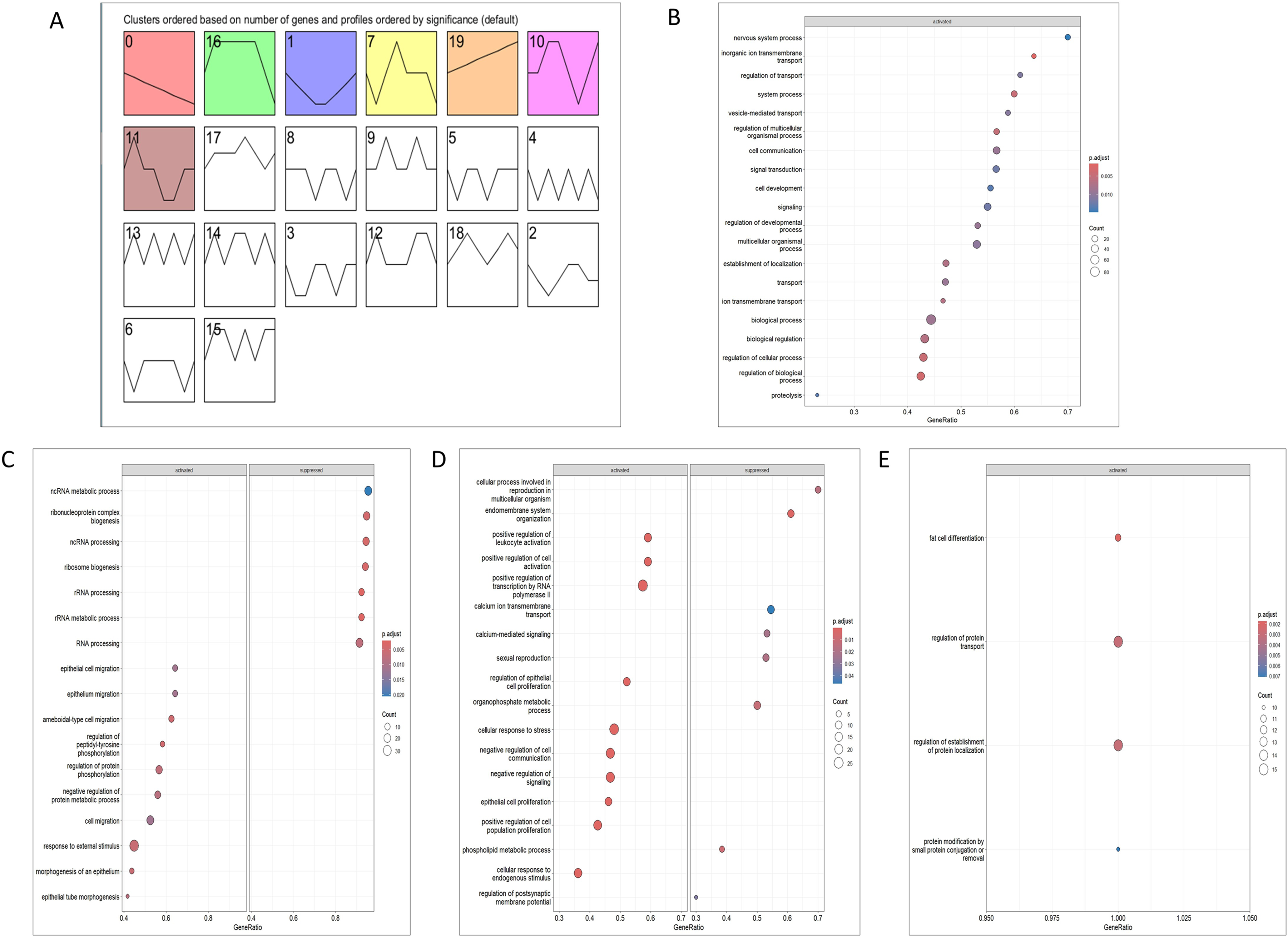
Short Time-Series Expression Miner (STEM) analysis of gene expression profiles. (A) Temporal expression trend analysis of differentially expressed genes (DEGs). Colored profiles represent significantly enriched expression patterns (p < 0.05). (B–E) Top Gene Ontology (GO) terms identified from pathway enrichment analysis of selected significant profiles.

To further investigate the function of these four profiles above, we performed GO pathway analyses to determine a significant enrichment pathway for each expression profile (*p*-value < 0.05) (Fig 2B-E). Profile 19 is most significantly enriched with GO terms like “Inorganic Ion transmembrane transport”, “ion transmembrane transport” etc. and most of the GO terms were related to transport related pathways. Changes in ion fluxes, especially calcium and metal ions, are well known to control T cell receptor signaling and cytokine release, suggesting that CXCL10 might cause a rapid ionic reprogramming. Profile 0 is predominantly characterized by the enrichment of pathways such as “positive regulation of cell activation”, “cell population proliferation”, “pathways involved in the negative regulation of signaling” and “cellular responses to stress”. This profile suggests that CXCL10 promotes T cell activation and expansion while simultaneously engaging regulatory circuits to maintain the balance between immune stimulation and immune homeostasis during infection. Genes of Profile 16 are involved in cell growth, cell proliferation and cell migration pathways. Such as “regulation of peptidyl-tyrosine phosphorylation”, “regulation of cell growth”, “regulation of chemotaxis”, “regulation of ERK1 and ERK2 cascade”, “cell migration” etc. These functions support T cell clonal expansion, cell trafficking to infection sites, and the establishment of effective immune responses against pathogens like *Mycobacterium tuberculosis*. Profile 1 is enriched in pathways such as “fat cell differentiation”, “regulation of protein transport”, “regulation of establishment of protein localization”. Although fat cell differentiation is less directly associated to immunity, this enrichment highlights the transcriptional programs associated with metabolic adaptation and lipid handling, both of which are vital for sustaining T cell function under inflammatory conditions. Therefore, these dynamic expression trends highlight the early activation and subsequent stabilization or adaptation of specific gene programs in response to CXCL10.

### 3.3. WGCNA Identifies Sodium Ion Channel Module Positively Correlated with Early CXCL10 Response

Weighted Gene Co-expression Network Analysis was employed to discover co-expressed gene modules across different time durations of stimulation in Jurkat T cells treated with CXCL10. Hierarchical clustering produced a dendrogram of nine distinct modules, each identified by a unique color, with unassigned genes grouped into a grey module. We then correlated module eigengenes with post-treatment time points to examine the relationship between CXCL10 treatment duration and gene co-expression (Fig 3). Then we performed enrichment analysis on those modules showing the highest positive correlation coefficient, in order to identify the most biologically relevant modules for our study.

**Figure 3.**
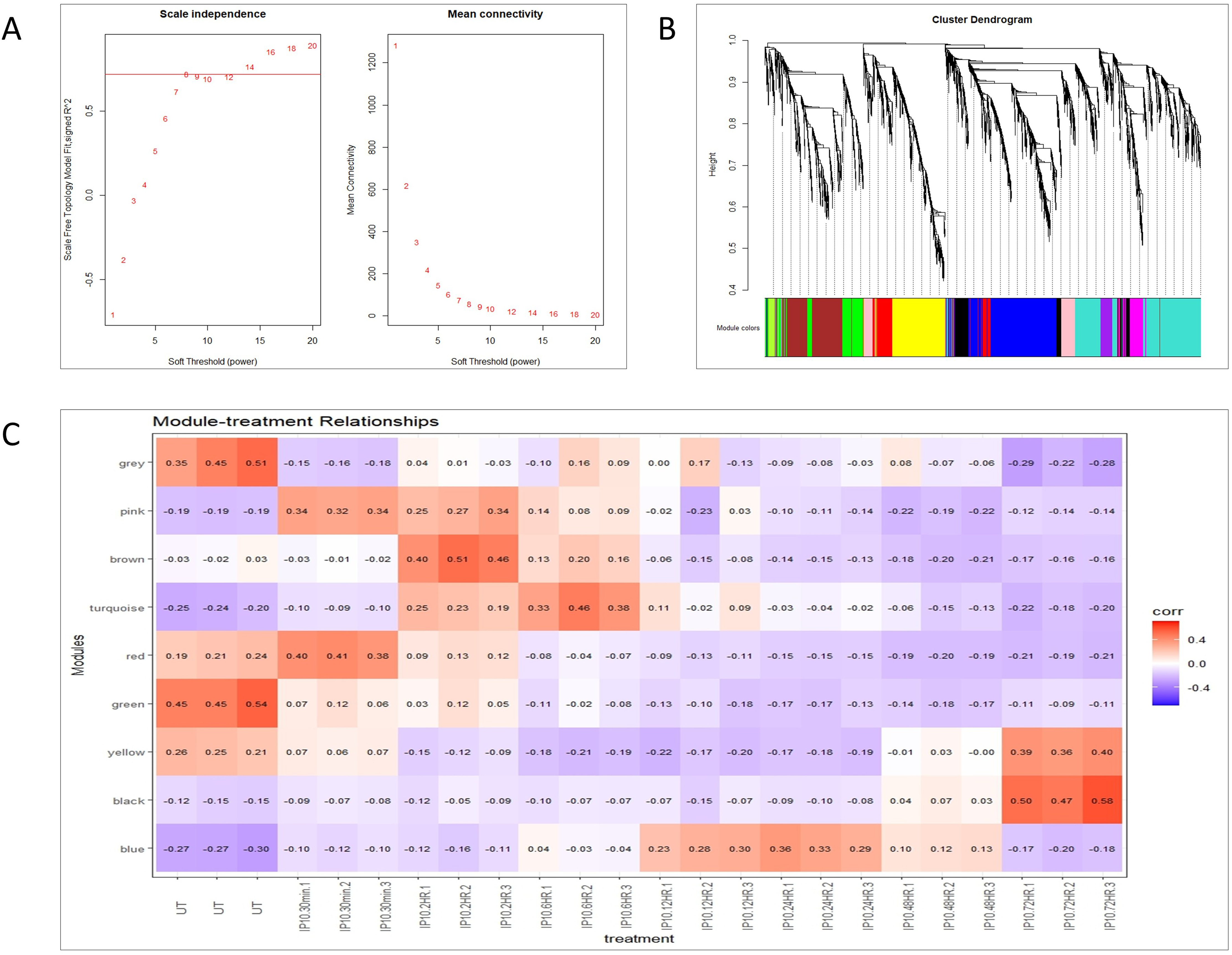
Gene co-expression network construction and module identification. (A) Determination of soft-thresholding power in WGCNA. The numbers in the panel are the power candidates. (B) Hierarchical clustering dendrograms of identified DEGs. Modules correspond to branches and are labelled by colors as indicated by color band. (C) Heatmap of module-treatment relationships. Red indicates a positive correlation with the time of treatment, and blue indicates a negative correlation.

Gene Ontology analysis of the brown module shows a strong positive correlation with 2 hours of CXCL10 treatment, and reveals significant enrichment of T cell activation pathways, such as “regulation of T cell activation,” “leukocyte activation involved in immune response,” and “CD4-positive, alpha-beta T cell activation” (Fig 4A). The turquoise module, which consists of the highest number of genes among all the modules, showed a strong positive correlation with the 6-hour post-treatment, indicating time-dependent gene regulation in response to CXCL10. Gene Ontology analysis showed that this module was enriched in ion transport processes, such as “sodium ion transport”, “import across plasma membrane”, “regulation of post synaptic calcium ion concentration” and molecular functions like “metal ion transmembrane transporter activity” and “cation channel activity” (Fig 4B). These results suggest that CXCL10 influences ion transport gene expression during T-cell response, which explains chemokine signaling to ionic homeostasis and T cell function. Conversely, the blue module, which exhibits a positive correlation at later time points of treatment, is highly enriched in genes involved in ribosome biogenesis, RNA processing, and protein folding, indicating a central role in ribosomal function and RNA metabolism (Fig 4C) Cytoscape analysis shows that hub genes of brown module such as FOXP3, STAT4,IL2RA,CD40LG and CXCR3 form a strong network that regulates T cell signalling, activation and cytokine responsiveness (Fig 4D). The central mediators of turquoise module are CD44, CCR7, CD27, NCR3 and JAK3, which links the role of CXCL10 to communication between immune cells and signal transduction (Fig 4E). The hub genes of blue module are DDX5, WDR43, HSPA1B, HSPA1A, and NOLC1, which are key regulators of RNA metabolism and protein homeostasis mechanisms (Fig 4F). This integrated network reveals that CXCL10 regulates a multi-phase cellular response, coupling immune activation with metabolic and transcriptional reprogramming.

**Figure 4.**
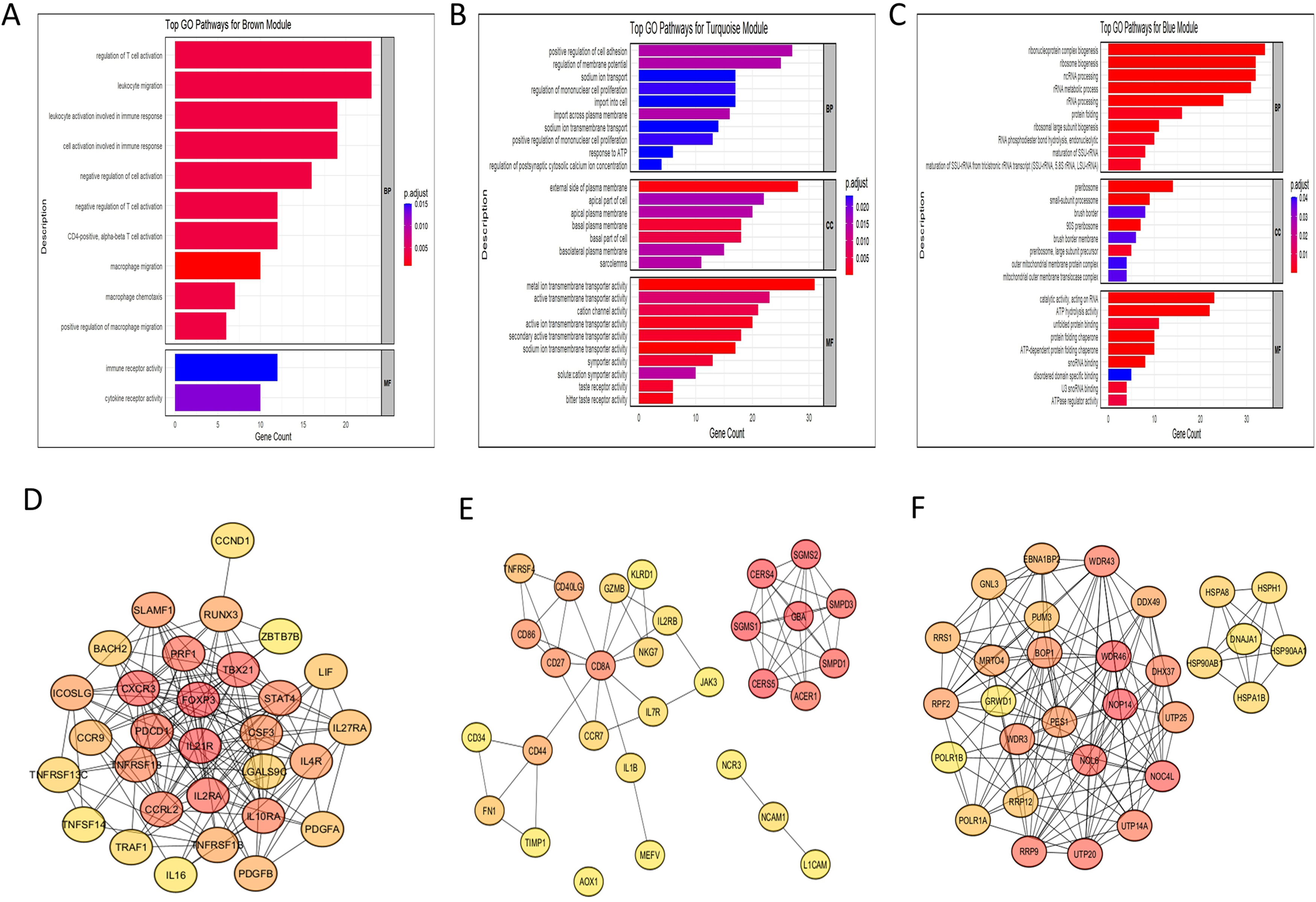
Functional enrichment and protein–protein interaction (PPI) networks of co-expression modules. (A–C) Gene Ontology (GO) enrichment analysis of the top biological processes (BP), cellular components (CC), and molecular functions (MF) associated with the Brown (A), Turquoise (B), and Blue (C) co-expression modules. Bar plots show the significantly enriched GO terms, ranked by gene count, with color intensity corresponding to adjusted p-values. (D–F) Protein–protein interaction (PPI) network visualization of genes from the Brown (D), Turquoise (E), and Blue (F) modules. Nodes represent genes, and edges represent predicted functional interactions.

Overlap analysis between WGCNA modules and STEM expression profiles showed significant associations between gene co-expression modules and temporal expression profiles. For example, profile 0, representing transiently upregulated genes after CXCL10 treatment early on and sustained downregulation later, significantly overlapped with the RED (46.5%), GREEN (44.1%), and BROWN (25.3%) modules. Profile 19, representing genes with gradual and sustained upregulation later, significantly overlapped with the BLUE (20.0%) and BLACK (17.7%) modules. Profile 1, which showed a gradual downregulation of gene expression from 6 to 24 hours, followed by a return to baseline expression level at later time points, significantly and specifically overlapped with the YELLOW (45.6%) module. These overlaps highlight the functional concordance between time-course expression trends and gene co-expression structure, demonstrating biologically relevant transcriptional modules regulated by CXCL10 over time.

### 3.4. CXCL10 Triggers a Rapid but Transient Activation Program in T Cells

To assess the immunological state of Jurkat T cells over time, we examined the expression of canonical T cell activation and differentiation markers. Heatmap analysis revealed an early upregulation of activation markers such as CD69, JUN, NFATC1, CD38, and TNF at 30 minutes and 2 hours post-treatment. These changes suggest a rapid but transient activation. Expression levels of these markers largely returned to pre-treatment levels by 24–72 hours, suggesting resolution of the activation state. Additionally, at later time points (12–72 hr), there was a progressive upregulation of exhaustion-associated genes, including PDCD1, HAVCR2, LAG3, TOX, BATF, and NFATC1, coupled with sustained expression of ENTPD1 and FOXP3 (Fig 5A). The temporal expression profiles of CD69, PD-1, LAG3, and CCR7 indicate that CXCL10 induces a dynamic activation program in Jurkat T cells. The induction of CD69 at 2 hours of treatment explains early T-cell activation downstream of CXCL10-CXCR3 signaling. In parallel, the sustained upregulation of PD-1 and LAG3, specifically at later time points (12 hours to 72 hours) (Figure 5B, Supplementary Figure 2), likely represents activation-induced inhibitory feedback rather than terminal T-cell exhaustion, as these receptors are known to be transiently induced following T-cell activation. In line with the observed increased expression levels of T cell activation markers, Gene set variation analysis (GSVA) also showed that early and mid-early enrichment scores for interferon-γ response pathway were induced by CXCL10 treatment, which also indicates the induction of T cell immune signaling (Supplementary Fig 3). These findings support a model in which CXCL10 induction initiates a short-lived activation program in T cells without committing them to full effector differentiation, and causing T cell exhaustion.

**Figure 5.**
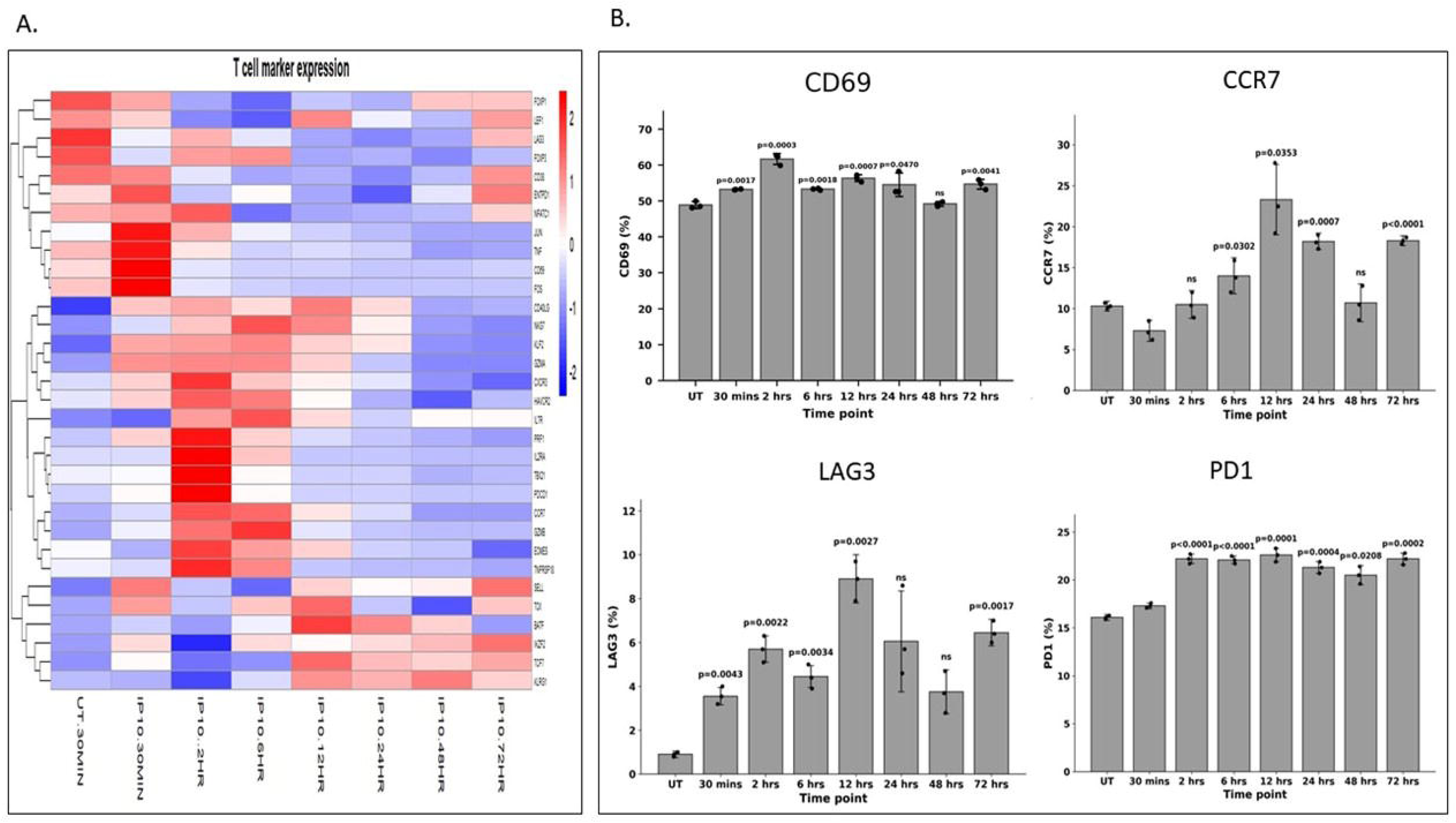
Heatmap analysis of differentially expressed T cell markers in CXCL10-treated Jurkat T cells. (A) Heatmap showing the expression dynamics of T cell marker genes across untreated (UT) and CXCL10-treated samples at multiple time points (30 min, 6 hr, 12 hr, 24 hr, 48 hr, 72 hr). Red indicates upregulation and blue indicates downregulation (Z-score normalized expression). (B) Flow cytometric quantification of surface expression of CD69, CCR7, LAG3, and PD-1 on Jurkat T cells following CXCL10 treatment across a time course (30 min to 72 h). Bar graphs represent the percentage of marker-positive cells (mean ± SD) at each time point; individual data points represent biological replicates (n = 3). Statistical significance was determined by comparing each treatment time point with the untreated control using an unpaired Student’s *t*-test.

### 3.5. qRT-PCR Validation Confirms RNA-Seq Findings in Independent CXCL10-Treated T Cell Set

To validate the RNA-seq data, we selected 7 DEGs, namely, SLC8A2, ATP2B2, CACNB4, SLC9A7, SLC39A10, KCNA3, and SLC40A1, for qRT-PCR analysis at seven different time points. Both RNA-seq and qRT-PCR data revealed that the strongest deregulation of gene expression occurred significantly between 2 to 12 hours post-treatment. Genes critical for calcium signaling, namely SLC8A2, ATP2B2, and CACNB4, exhibited significant upregulation. Expression of SLC8A2 was increased by 2.47-fold (p < 0.05), ATP2B2 by 8.76-fold (p < 0.001), and CACNB4 by 7.04 (p < 0.01). Similarly, the ion transporter genes SLC9A7 and SLC39A10 were downregulated, showing maximum decrease of 0.19-fold (p < 0.001) and 0.18-fold (p < 0.001), respectively. In contrast, KCNA3, a voltage-gated potassium channel vital for T-cell activation, was significantly downregulated to 0.31-fold (p < 0.001), while SLC40A1 experienced a moderate reduction to 0.48-fold (p <0.001) (Fig 6) (Supplementary file 2).

**Figure 6.**
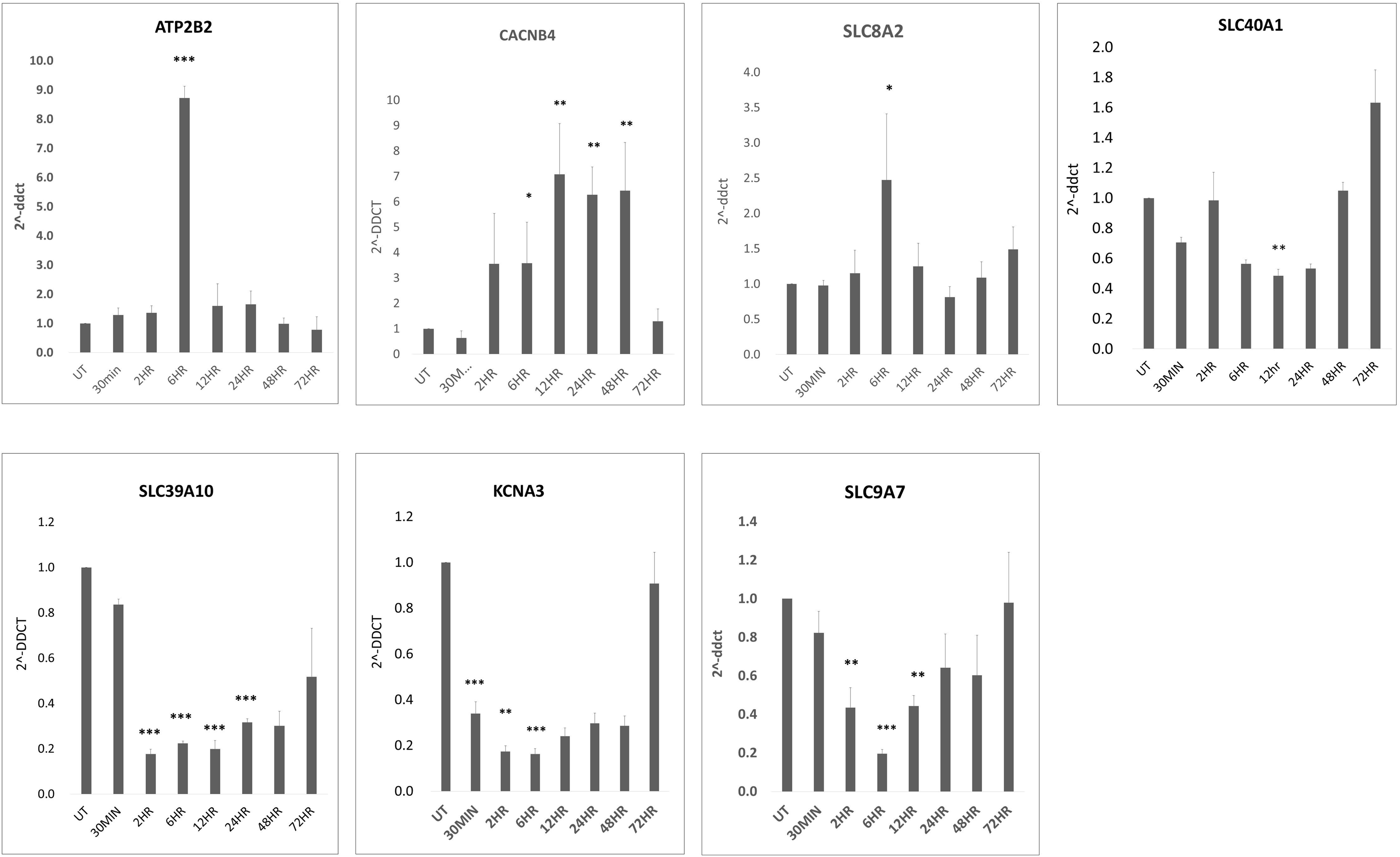
Validation of ion transport–related gene expression by qRT-PCR independent set of CXCL10-treated Jurkat T cells. Relative mRNA expression levels of 7 selected genes were quantified by qRT-PCR at multiple time points (30 min to 72 hr) post CXCL10 treatment, compared to untreated (UT) control. Bars represent mean ± SD from three biological replicates (n=3). Statistical significance compared to UT is indicated as **p < 0.01, ***p < 0.001.

The transcriptional effects of CXCL10 were significantly reduced by treatment with the CXCR3 inhibitor AMG487. RT-PCR analysis verified that several CXCL10-induced genes, such as CACNB4 (∼0.13 fold), ATP2B2 (∼0.5 fold), SLC39A10 (∼ 4.8-fold), KCNA3 (∼0.89 fold), SLC40A1 (∼1.17 fold), SLC8A2 (∼0.45) and SLC9A7 (∼1.18 fold) showed a notable reversal of their expression changes upon AMG487 pre-treatment (Supplementary Fig 4, Supplementary file 3) This reversal suggests that CXCR3-CXCL10 signaling plays a major role in the regulation of these ion-transport-related genes.

### 3.6. CXCL10 Triggers Coordinated Intracellular Sodium and Calcium Signaling

To determine whether CXCL10 induces ion flux associated with early T-cell activation, Jurkat E6. 1 T cells were treated with CXCL10 for 2, 6, and 12 hours, and intracellular sodium and calcium levels were measured using the fluorescent probes SBFI-AM and Fluo-4 AM, respectively. Similarly, CXCL10 treatment produced a significant, time-limited rise in intracellular calcium. At 2hr, highest mean fold change was observed (3.13 ± 0.75) compared to untreated (p = 0.039), and remained significantly elevated till 6 hr (2.28 ± 0.50-fold; p = 0.048). By 12hr, calcium levels had returned to baseline (1.24 ± 0.23-fold), similar to the level in untreated cells (p = 0.209). Co-treatment with AMG487 inhibited this response at every matched time point: (2.12 ± 0.54-fold at 2 h, 1.96 ± 1.03-fold at 6 h, and 0.70 ± 0.41-fold at 12 h), lowering the level with no significant difference compared to untreated cells (p = 0.070, 0.248, and 0.342, respectively) (Figure 7B). The diminished calcium response following CXCR3 antagonism suggests CXCL10-induced calcium influx is mediated through the CXCR3 signaling pathway.

**Figure 7.**
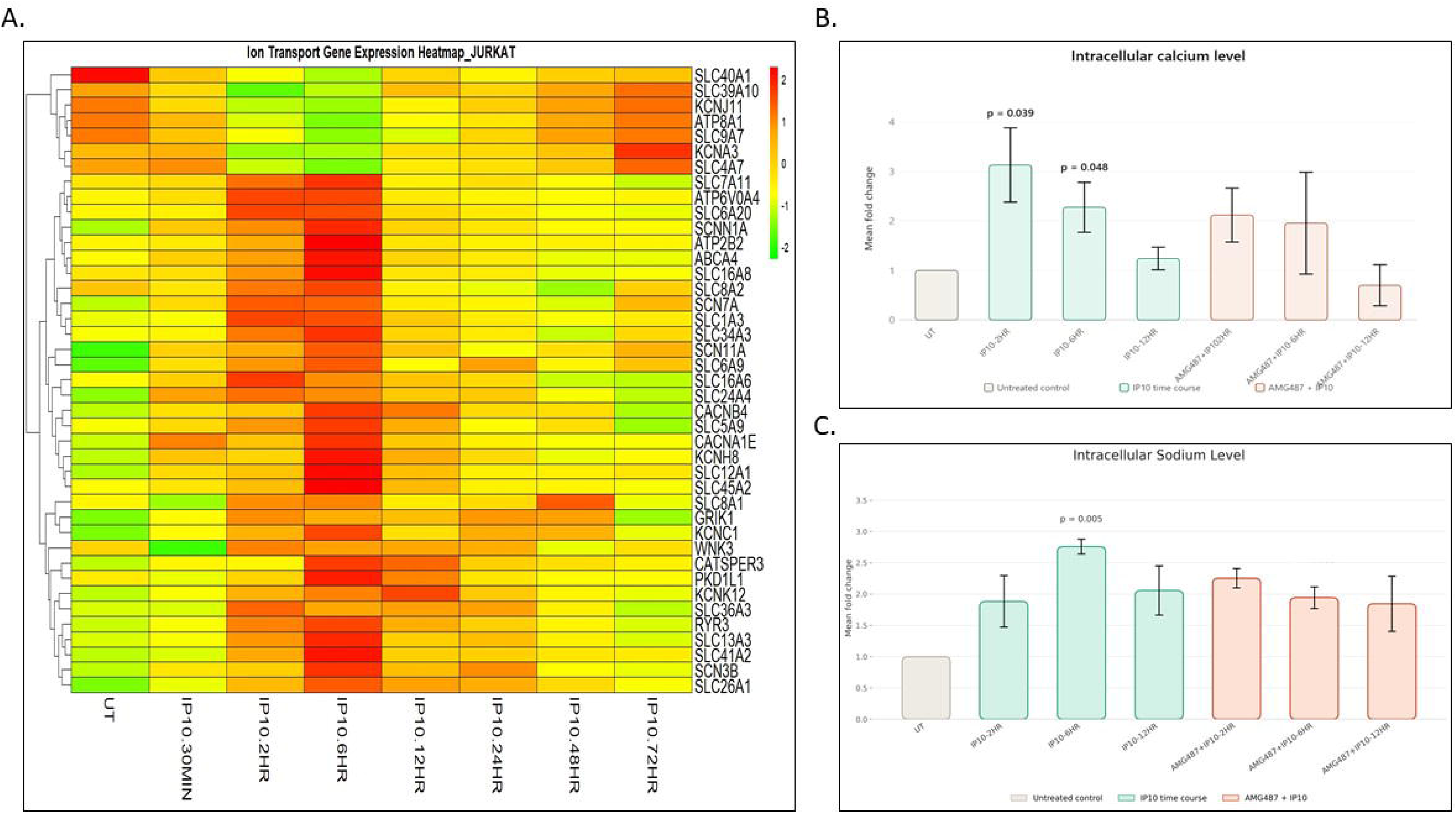
CXCL10 induces CXCR3-dependent upregulation of ion transport gene expression and intracellular Ca^+2^/Na^+^ flux in Jurkat T cells. (A) Heatmap showing hierarchical clustering of ion transport-related gene expression (SLC-family transporters, ion channels, and associated regulatory genes) in Jurkat T cells treated with CXCL10 (IP10) across a time course (30 min to 72 h) relative to untreated controls (UT). Color scale represents row-normalized (z-score) expression, with red indicating higher relative expression and green indicating lower relative expression. (B, C) Quantification of intracellular calcium (B) and sodium (C) levels in Jurkat T cells, measured by Fluo-4-AM and SBFI-AM fluorescence, respectively, and expressed as mean fold change relative to untreated control (UT). Cells were treated with CXCL10 alone for 2, 6, or 12 hours or pretreated with the CXCR3 antagonist AMG487 prior to CXCL10 treatment for the same time points, to assess CXCR3-dependence of the flux response. Data represent mean ± SD (n = 3). Statistical significance was determined by comparing each treatment time point with the untreated control using an unpaired Student’s *t*-test.

Treatment of Jurkat cells with CXCL10 induced a time-dependent increase in intracellular sodium levels relative to untreated (UT) controls, as measured by fold change in fluorescence signal (normalized to background and UT, n =3 independent experiments; Figure 7C). CXCL10 stimulation increased mean intracellular sodium levels at all time points tested, with the response peaking at 6 hours (2.76 ± 0.12-fold vs. UT, p = 0.0045) before declining at 12 hours (2.06 ± 0.39-fold, p = 0.115). The increase in gene expression of sodium channel proteins at RNA level did not reflect the protein level at 2 hours (1.88 ± 0.41-fold), suggesting RNA synthesis may not always correlate with protein. The presence of CXCR3 antagonist, AMG487, partially inhibited sodium flux at 2 hours (2.26 ± 0.15-fold, p=0.057), 6 hours (1.94 ± 0.17-fold, p=0.078), and 12 hours (1.85 ± 0.44-fold, p = 0.194). Overall, these results indicate that CXCL10 rapidly and transiently elevates intracellular sodium in Jurkat cells, with the effect most pronounced at 6 hours.

### 3.7. Shared Alterations in Expression of Ion Transporter Genes in CXCL10-Treated T Cells and TB Patient Samples

To assess the clinical relevance of CXCL10-induced transcriptional changes observed in Jurkat T cells, we performed RNA-seq on T cells isolated from active tuberculosis (TB) patients (n = 10) and healthy controls (n = 10) (Fig 8). Principal component analysis (PCA) showed a clear separation of gene expression between TB cases and healthy controls, with the first principal component (PC1) explaining 65% of the total variance and PC2 accounting for 9%. We identified a similar expression pattern in a few differentially expressed genes linked to ion transport mechanisms (Fig 8A). GSEA analysis showed that upregulated pathways are associated with ion transport, including potassium transmembrane transport, ion binding and transporter activity processes, suggesting coordinated regulation of ionic homeostasis in diseased condition (Fig 8C, 8D). Notably, several metal ion–related transporters, including SLC39A10 (zinc), SLC40A1 (iron), and SLC24A4 (calcium/sodium), as well as ion channel genes such as KCNA3, showed similar expression patterns in both CXCL10-treated Jurkat cells and TB patient T cells (Table 1). Correlation analysis revealed that elevated CXCL10 levels are associated to modulation of ion transport–related genes during disease (Fig 8E). We also validated the gene expression pattern of selected genes through qRT-PCR analysis, in which ΔCt values demonstrated notable differential expression of KCNA3, SLC39A10, SLC9A7, and SLC24A4 between TB cases and controls, confirming altered regulation of ion transport–related genes (Fig 8F).

**Figure 8.**
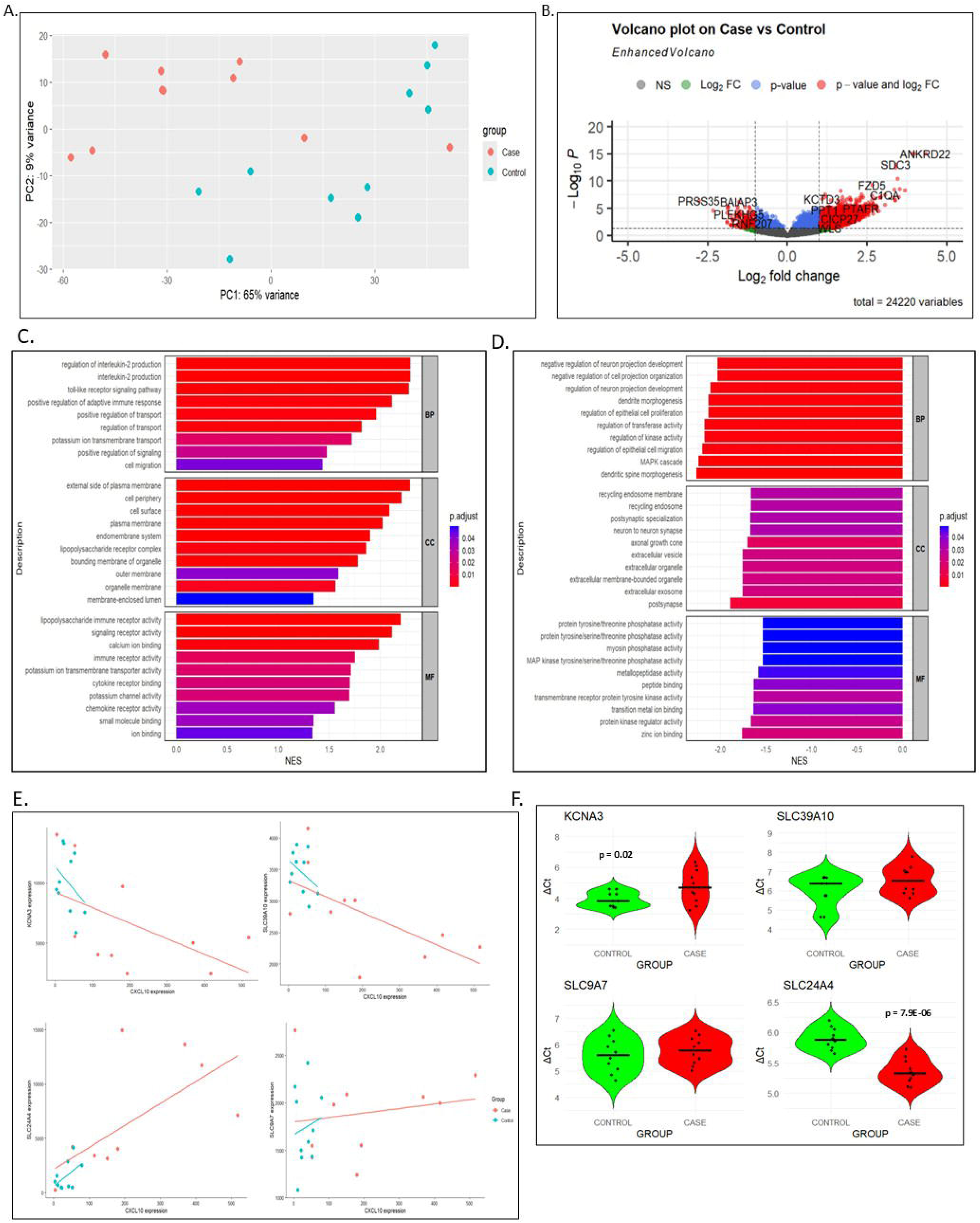
Transcriptomic validation of CXCL10-induced gene expression changes in T cells from active tuberculosis (TB) patients and controls. (A) Principal component analysis (PCA) showing clustering of TB cases and healthy controls based on gene expression profiles (B) Volcano plot displaying differentially expressed genes (DEGs) between case and control samples. Red dots represent genes with both significant adjusted p-value and log_2_ fold change, blue dots indicate significant p-values only (C) Gene Ontology (GO) enrichment of upregulated DEGs, (D) GO enrichment of downregulated DEGs, similarly classified into BP, CC, and MF categories. The bar length indicates the number of DEGs associated with each GO term, while color scale denotes adjusted p-value. (E) Correlation analysis between CXCL10 expression and selected ion transport–related genes, indicating positive and negative associations across study groups. (F) qRT-PCR validation of selected metal ion transport–related genes showing consistent expression trends between RNA-seq data and validation results. Statistical significance compared to UT is indicated as p values.

We further compared the Jurkat time-course data with two other independent datasets (Supplementary Fig. 5A). The early (2 h) response showed significant concordance with CXCL10-stimulated primary CD8^+^ T cells (GSE192679), whereas later responses (24–48 h) correlated significantly with T-cell transcriptomes from both TB cohorts (GSE161829: p = 0.0043 and 0.014; our cohort: p = 0.024 and 0.0042; Supplementary Fig. 5B). Shared transcriptional changes were enriched in negative regulation of JAK–STAT signalling, with consistent induction of SOCS3 across all datasets and SOCS1 in at least three, suggesting engagement of STAT-dependent negative feedback (Supplementary Fig. 5C). Among ion transport genes, KCNA3 was downregulated in Jurkat cells and both TB datasets, reaching significance in GSE161829, while KCNN4 and STIM1 were also reduced in CXCL10-treated Jurkat cells. These coordinated changes suggest that CXCL10-induced calcium entry is accompanied by reduced expression of ion transport components involved in sustaining calcium influx, indicating potential negative feedback at both signalling and ion transport levels.

These results suggest that CXCL10 plays a conserved role in regulating metal ion transport and binding pathways, which may be critical for shaping T cell responses in tuberculosis.

## 4. Discussion

Tuberculosis is characterized by elevated circulating levels of CXCL10 (IP-10), a chemokine that plays a central role in T-cell-mediated immunity. CXCL10 is primarily induced by IFN-γ and plays a key role in recruiting CXCR3-expressing T cells to sites of infection. Although its primary role in immune cell trafficking is well established [31][32], persistently elevated levels of this chemokine may influence other T-cell function in chronic infection conditions. This emphasizes the importance of examining T cells responses to sustained CXCL10 exposure over time in order to figure out whether this chemokine ultimately enhances protective immunity or contributes to altered immune regulation. A comprehensive characterization of T cell transcriptional responses to CXCL10 in the context of TB could help reveal novel mechanisms of immune modulation and identify potential targets for host-directed therapies.

In this study, we employed a time-course transcriptomic approach to capture the dynamic gene expression changes induced by CXCL10 stimulation in Jurkat T cells. Time-resolved data allowed us to investigate the temporal nature of the T cell response and to identify early and late transcriptional signatures. Short Time-series Expression Miner (STEM) analysis revealed distinct expression profiles enriched for cell activation, DNA repair, and cell cycle regulation pathways, highlighting the sequential engagement of cellular programs in response to CXCL10. In parallel, Weighted Gene Co-expression Network Analysis (WGCNA) uncovered co-expressed gene modules that strongly correlated with specific time points, further validating the temporal regulation of T cell activation. Together, these analyses uncovered both known and novel aspects of T cell biology, with several modules implicating functional responses that may be relevant in the context of TB infection.

A particularly intriguing finding from our analysis was the consistent enrichment of ion transport and inorganic ion transmembrane transport pathways among the differentially expressed gene profiles. Ion channels and transporters have long been recognized for their roles in basic cellular physiology, but emerging evidence now shows that they are also central to immune cell signaling [33]. Our data suggest that CXCL10 stimulation modulates the expression of genes involved in calcium, sodium, and metal ion transport, which may in turn regulate T cell activation, cytokine production, and survival. Interestingly, CXCL10 did not induce uniform increase in all ion transport-related genes but instead selectively regulated transporters involved in activation-associated ion signaling. While CACNB4, ATP2B2, and SLC8A2 were upregulated, SLC9A7 was downregulated. Unlike the other transporters, SLC9A7 primarily functions in Golgi and endosomal pH regulation rather than plasma membrane sodium influx. Therefore, its reduced expression is unlikely to counteract the observed increase in intracellular sodium. Instead, this selective pattern of gene regulation suggests that CXCL10 orchestrates a targeted ion transport program that supports early T-cell activation while simultaneously remodeling intracellular ion homeostasis. These transcriptional changes closely parallel the functional sodium and calcium flux observed following CXCL10 stimulation.

CXCL10-treated T cells indicate downregulation of several ion–homeostasis genes and upregulation of Ca^2+^ and Na^+^ ion channel genes, consistent with an early surge in signaling followed by strong feedback control. Reduced SLC9A7/NHE7, a Golgi Na^+^/H^+^ exchanger that acidifies the Golgi and supports trafficking, might reduce cytokine processing and secretion after the initial cell activation [34][35]. Diminished SLC39A10/ZIP10, a TCR-induced Zn^2+^ importer essential to sustain DNA replication and survival in activated T cells, aligns with a proliferative drive and effector function [36]. Lower KCNA3/Kv1.3—a key K^+^ channel that maintains membrane potential to sustain CRAC-mediated Ca^2+^ entry and NFAT-dependent cytokines—predicts dampened Ca^2+^ plateaus and reduced cytokine transcription as activation resolves [37]–[39]. Reduced SLC40A1/ferroportin, the sole cellular iron exporter, implies greater intracellular iron retention; iron availability shapes T-cell metabolism and differentiation, so limiting export can modulate effector programs during resolution [40][41]. Conversely, increased CACNB4 (CaVβ4), a voltage-gated Ca^2+^ channel subunit, might elevate Ca^2+^ extrusion machinery (SLC8A2/NCX2 and ATP2B2/PMCA2), which leads to remodelling of Ca^2+^ kinetics. The initial efficient Ca^2+^ spikes (via β-subunit–linked channel regulation) eventually result in rapid clearance to prevent calcium cytotoxicity and terminate NFAT signaling [42][43].

Host cells utilize various ion transporters as part of their defense strategy against Mycobacterium tuberculosis (Mtb) [44][45]. Emerging studies suggest that ion transporters play significant roles in tuberculosis (TB) defence by modulating both host and pathogen responses. The calcium ion channel TRPV4 is involved in host immune responses to Mycobacterium tuberculosis, with its absence leading to altered proinflammatory responses and changes in bacterial control during different infection phases, suggesting a complex regulatory role in TB immunity [46]. Additionally, potassium channels like Kir2.1 can negatively regulate protective responses, as their inhibition leads to increased oxidative burst, autophagy, and T cell costimulatory molecule expression, thereby reducing mycobacterial survival [47]. Host metal transporters such as Nramp1 and ZIP8 restrict Mtb growth by limiting phagosomal Fe and Zn as part of nutritional immunity [48]–[50]. Other studies have investigated the involvement of K^+^, Na^+^, Cl^-^ channels and their regulatory elements in the immune response to Mtb infection [51]. Disruption of ion channels, such as, Orai1/STIM1, Kv1.3, KCa3.1, TRPM7, LRRC8C/VRAC, MAGT1, and ZIP family transporters—can affect immune responses, leading to immunodeficiency or controlled immune suppression [52]. These findings highlight that both host and bacterial ion transporters are promising targets for enhancing TB defense and developing new therapeutic strategies. Taken together, these findings indicate that modulation of ion transport pathways can significantly influence T-cell function during *M. tuberculosis* infection.

Consistently, our in vitro data indicate that CXCL10 triggers a brief activation phase involving metal ion transport processes such as sodium and calcium fluxes, which may help activate immune responses while preventing prolonged inflammation. The subsequent sustained expression of PD-1 and LAG3 suggests the engagement of physiological inhibitory feedback mechanisms that regulate T-cell activation [53]. The upregulation of CD69 at early time points, followed by sustained PD-1 and LAG3 expression, suggests that CXCL10-CXCR3 signaling initiates T-cell activation while subsequently engaging physiological inhibitory feedback mechanisms to regulate the activation response. These findings support a model of controlled T-cell activation rather than terminal T-cell exhaustion. Additionally, the concordant changes in ion transporter expression between CXCL10-treated Jurkat cells and T cells from TB patients support the in vivo relevance of our in vitro findings. Moreover, comparisons across multiple datasets show that the early CXCL10 response in Jurkat cells is also seen in primary CD8^+^ T cells, suggesting a conserved T-cell response. Later changes partially resembled T cells from patients with active TB, consistent with sustained CXCL10 expression during disease (Azzurri et al., 2005). Shared genes highlighted JAK/STAT signalling, with induction of SOCS1, SOCS3 and CISH indicating activation alongside negative feedback (Yoshimura et al., 2007). KCNA3 downregulation in Jurkat cells and active TB T cells may reduce Kv1.3-mediated membrane stability and Ca^+2^ entry, potentially contributing to the transient calcium response (Wulff et al., 2003; Chandy et al., 2004). This also links our findings to reduced Kv1.3 expression in TB and its reported role in protective T-cell memory (Singh et al., 2016). Together, these findings imply that the ion transport machinery may serve as a regulatory interface between chemokine signaling and T cell function, especially under inflammatory conditions such as TB.

While this study provides novel insights into the transcriptional landscape of CXCL10-stimulated T cells, some limitations must be acknowledged. Several key findings from the Jurkat cell model were supported by our transcriptome analysis of primary T cells isolated from patients with active TB. However, the CXCL10-induced changes in ion transporter expression were assessed only at the transcript level, and validation in larger independent TB cohorts would further strengthen relevance of these findings. Nonetheless, the time-course transcriptomic approach applied here has revealed dynamic regulatory networks in T cells and uncovered a potentially underappreciated role of ion transport in TB-related immunity.

Future studies exploring these mechanisms in primary cells and disease models will be instrumental in advancing our understanding of T cell-mediated host defense and in identifying novel therapeutic targets for TB.

## 5. Conclusion

In conclusion, our study identifies CXCL10 as a functional regulator of T-cell responses beyond its established role as a chemokine. We show that CXCL10 induces T-cell activation over time with coordinated changes in ion transport-related genes and intracellular Ca^2+^ and Na^+^ levels. Additional transcriptomic analyzes reveal ion transport and T-cell activation as prominent features of CXCL10 mediated signaling with validation in TB patient derived T-cell transcriptomes. This study indicates that CXCL10 can regulate T cell function by modulating ionic homeostasis, which demonstrates a novel link between chemokine signaling, ion transport and T-cell activation and provides new insights into the functional role of CXCL10 in tuberculosis-associated immune responses.

## Supporting information

Graphical abstract

## CRediT Authorship Statement

**SO:** Investigation, Data curation, Methodology, Formal analysis, Visualization, Writing-Original draft preparation, Writing-Reviewing and Editing **IH:** Methodology, Supervision, Reviewing and Editing **GB:** Methodology, Supervision, Reviewing and Editing, **AH:** Investigation, Methodology **SB**: Investigation, Data curation, Formal analysis, Writing-Reviewing and Editing. **BP**: Conceptualization, Data curation, Formal analysis, Funding acquisition, Methodology, Project administration, Supervision, Writing-Original draft preparation, Writing-Reviewing and Editing.

## Ethical Approval

The study was conducted after obtaining approval from the Institutional Ethics Committees of BRIC-National Institute of Biomedical Genomics, Kalyani and College of Medicine & Jawaharlal Nehru Memorial Hospital (COMJNMH), Kalyani.

## Acknowledgements

We are thankful to Dr. Tamalika Kundu, Sudeshna Here, Monika Saren and all the clinicians of COMJNMH who participated in clinical evaluation. We are also thankful to the study participants who donated their samples. We sincerely thank Dr. Soumitra Mohanty and Dr. Mahua Maulik for valuable technical assistance and guidance with the intracellular calcium and sodium flux assays. SO is thankful to University Grants Commission, India for her fellowship.

---

**Supplementary Figure 1: Flow cytometric analysis of activation markers in naive and activated Jurkat T cells.** (A) Flow cytometry dot plots showing the expression of CD69, CD25, and CXCR3 on naive (upper panels) and activated (lower panels) T cells. The percentages of marker-positive cells are indicated within the gates. (B) Bar plot representing mean percentages of CD69^+^, CD25^+^, and CXCR3^+^ cells in naive versus activated T cells (n=3). Statistical significance was determined using a t-test (*p < 0.05, **p < 0.01, ***p < 0.001).

**Supplementary Figure 2: Effect of CXCR3 inhibition on CXCL10-induced gene expression in Jurkat T cells.** Relative mRNA expression levels of 4 selected genes were quantified by qRT-PCR under different treatment conditions: untreated (UT), CXCL10 only, and co-treatments of AMG487 with CXCL10. Bars represent mean ± SD from three biological replicates (n=3). Statistical significance compared to UT is indicated as *p < 0.05, **p < 0.01, ***p < 0.001.

**Supplementary Figure 3: Gene set variation analysis (GSVA) showing dynamic pathway activity following CXCL10 stimulation.** (A) Heatmap showing GSVA enrichment scores of hallmark pathways across untreated (UT) and CXCL10-treated samples at multiple time points (30 min, 6 h, 12 h, 24 h), with hierarchical clustering illustrating temporal pathway responses. (B–F) Differential GSVA pathway activity represented as t-scores comparing UT with CXCL10-treated cells at 30 min (B), 2 h (C), 6 h (D), 12 h (E), and 24 h (F). Pathways with positive t-scores (blue) indicate activation, while negative t-scores (green) indicate suppression upon CXCL10 exposure.

**Supplementary Figure 4. Cell surface expression of CD69, CCR7, LAG3 and PD1 on T cells after CXCL10 treatment over time.** Representative flow cytometry plots of cells left untreated (UT) or treated with CXCL10 (100 ng/ml) for 30 min, 2, 6, 12, 24, 48 and 72 h. Each plot shows marker fluorescence (x-axis) against side scatter (y-axis). Gates were set using unstained controls. Each panel shows the replicate with the highest percentage of positive cells out of n = 3 biological replicates per condition.

**Supplementary Figure 5. The CXCL10-induced transcriptional response in Jurkat T cells is comparable in primary T cells and in T cells from patients with active tuberculosis.** Four datasets were compared: the CXCL10 time course in Jurkat T cells generated in this study (0.5–72 h versus untreated control, n = 3 per time point); primary human CD8^+^ T cells stimulated with CXCL10 for 2 h (GSE192679, n = 3 per group); sorted memory CD4^+^ T cells from patients with active TB versus TB-negative controls (GSE161829, n = 102); and CD3^+^ T cells from patients with active TB versus healthy controls from the present cohort (n = 20). All datasets were analysed with DESeq2 and matched on Ensembl gene identifiers.

(A) Heatmap of log_2_ fold change for the common significantly differentially expressed (adjusted p < 0.05) genes. Rows are ordered by hierarchical clustering and selected genes are labelled; columns are grouped by dataset as indicated by the colour bar. Colour denotes log_2_ fold change relative to the respective control, scaled from −3 (blue) to +3 (red).

(B) Directional concordance between the Jurkat time course and each TB cohort, calculated as the difference in median Jurkat log_2_ fold change between the genes upregulated and downregulated in that cohort. Positive values indicate concordant regulation. *p < 0.05 (two-sided Wilcoxon rank-sum test).

(C) Heatmap of log_2_ fold change for canonical JAK/STAT target genes significantly differentially expressed (adjusted p < 0.05) shown across the same datasets. Colour is scaled from −2.5 (blue) to +2.5 (red).

