## Supplementary figures and images for "CXCL10-Mediated Ion Transport: A Key Regulator of T Cell Immunity in *Mycobacterium tuberculosis* Infection"

### Graphical abstract

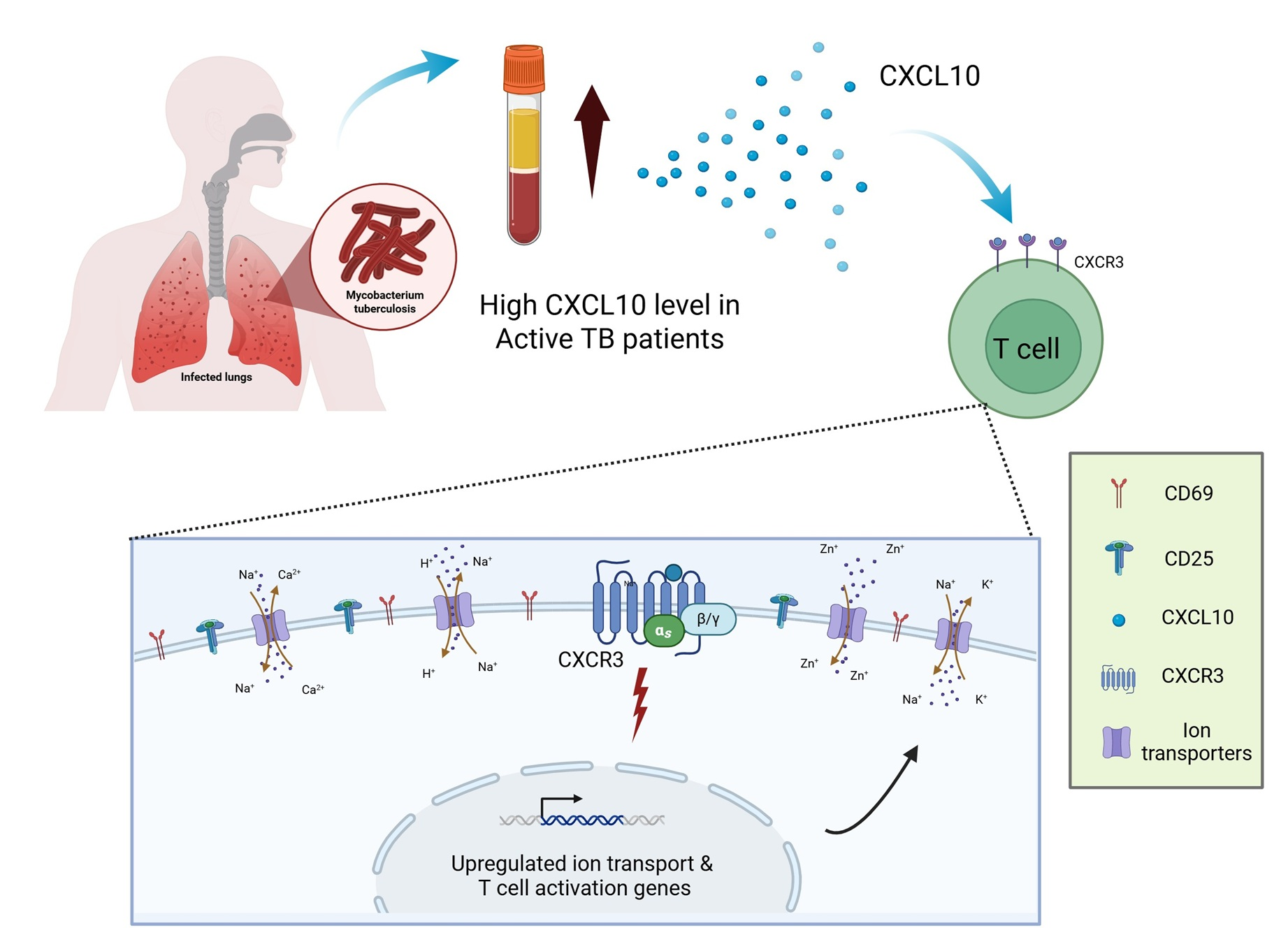

### Supplementary figure 1

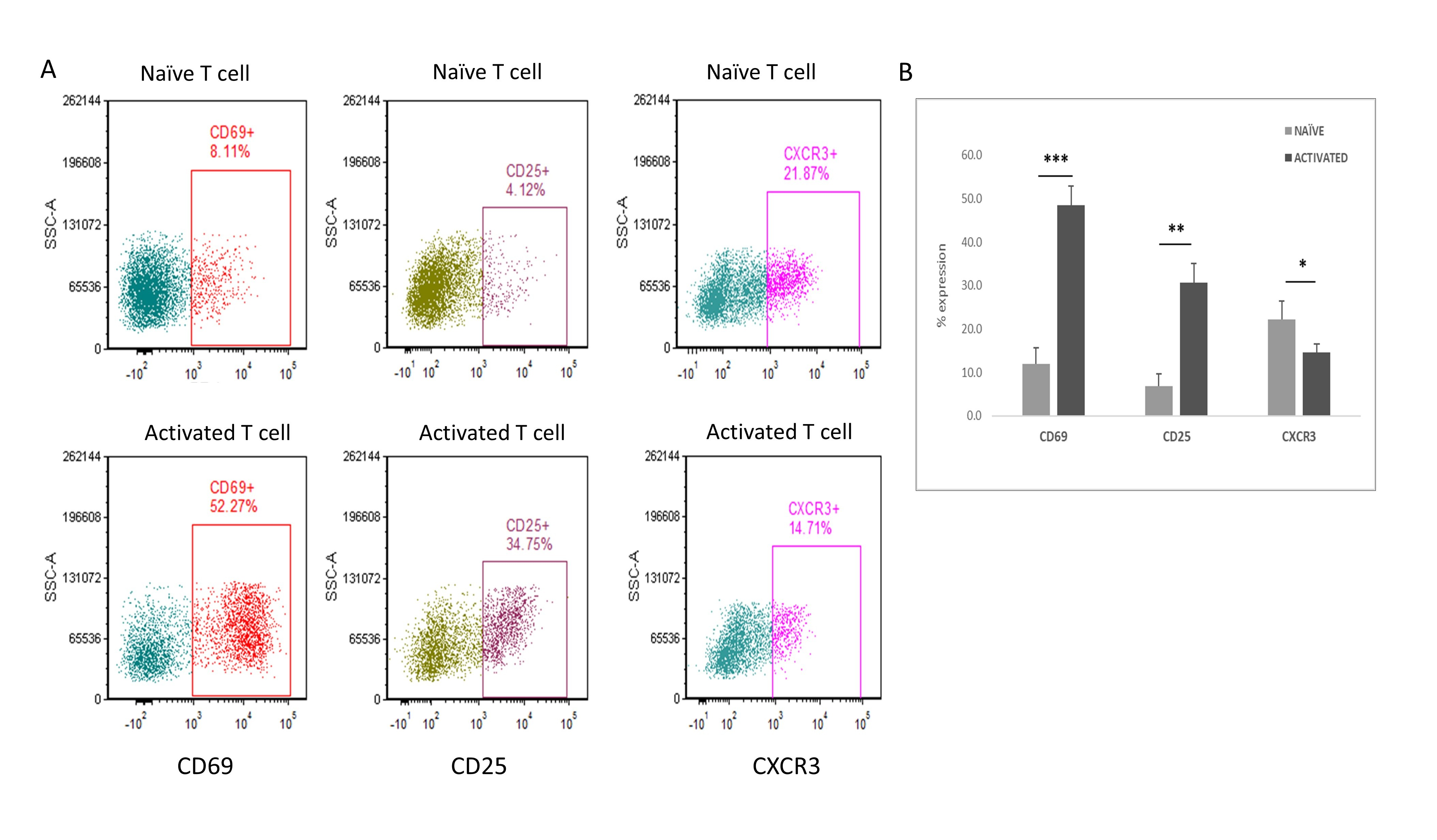

### Supplementary figure 2

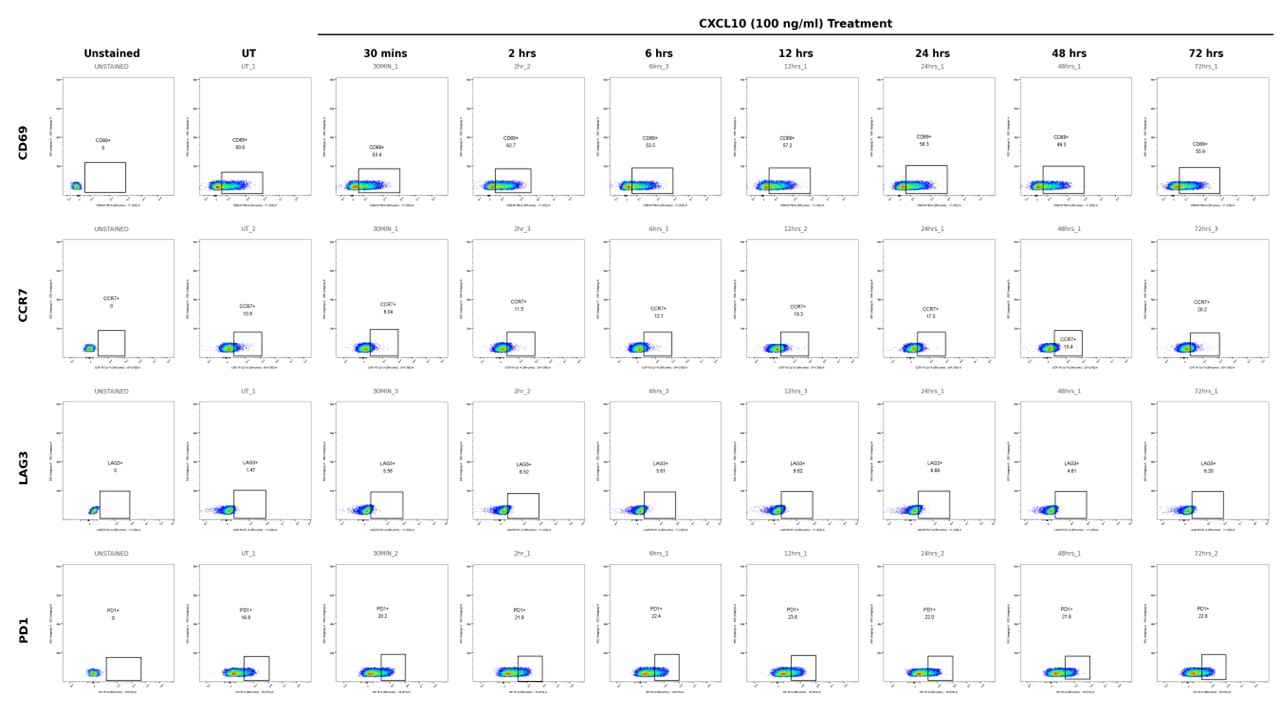

### Supplementary figure 3

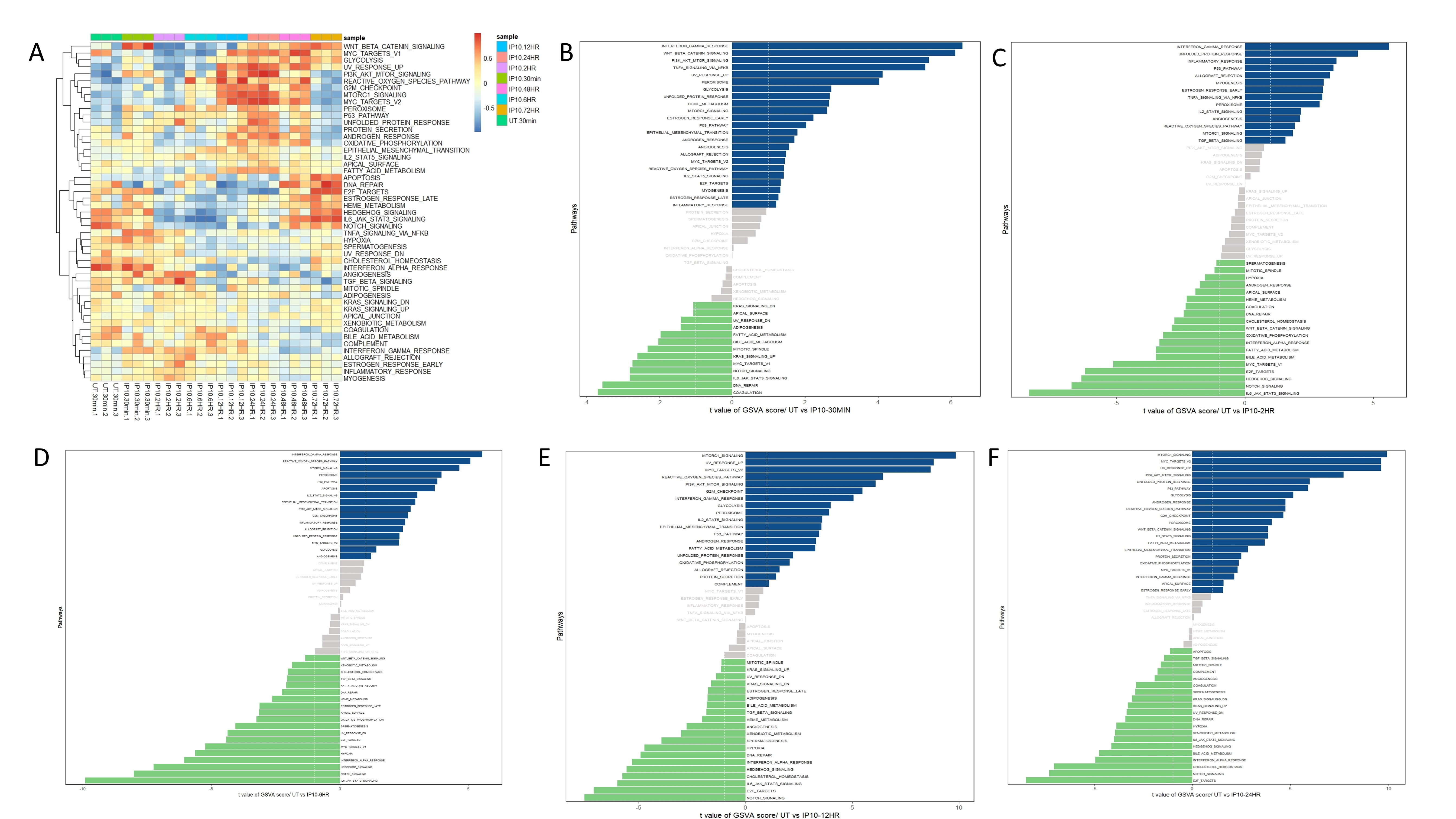

### Supplementary figure 4

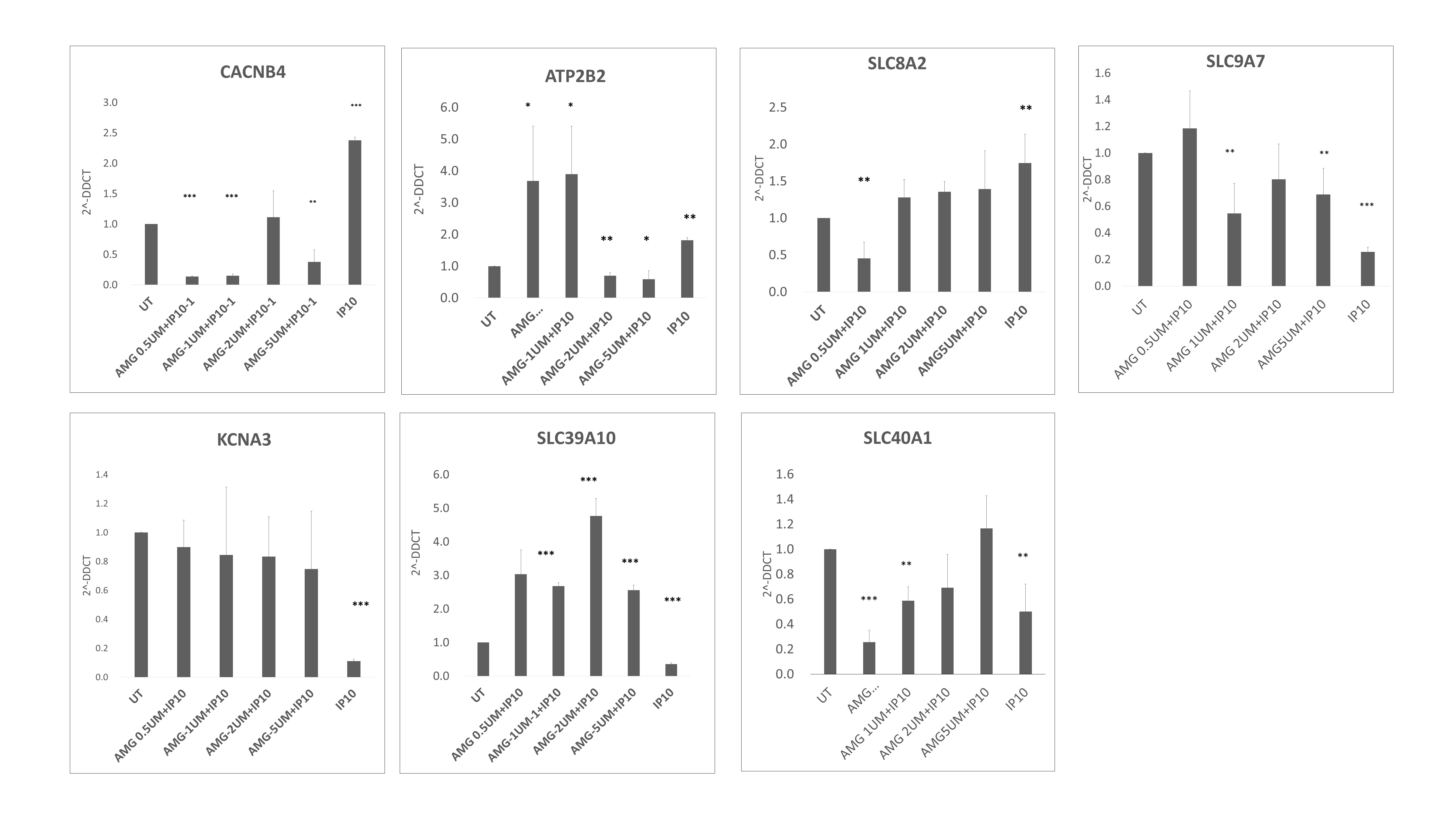

### Supplementary figure 5

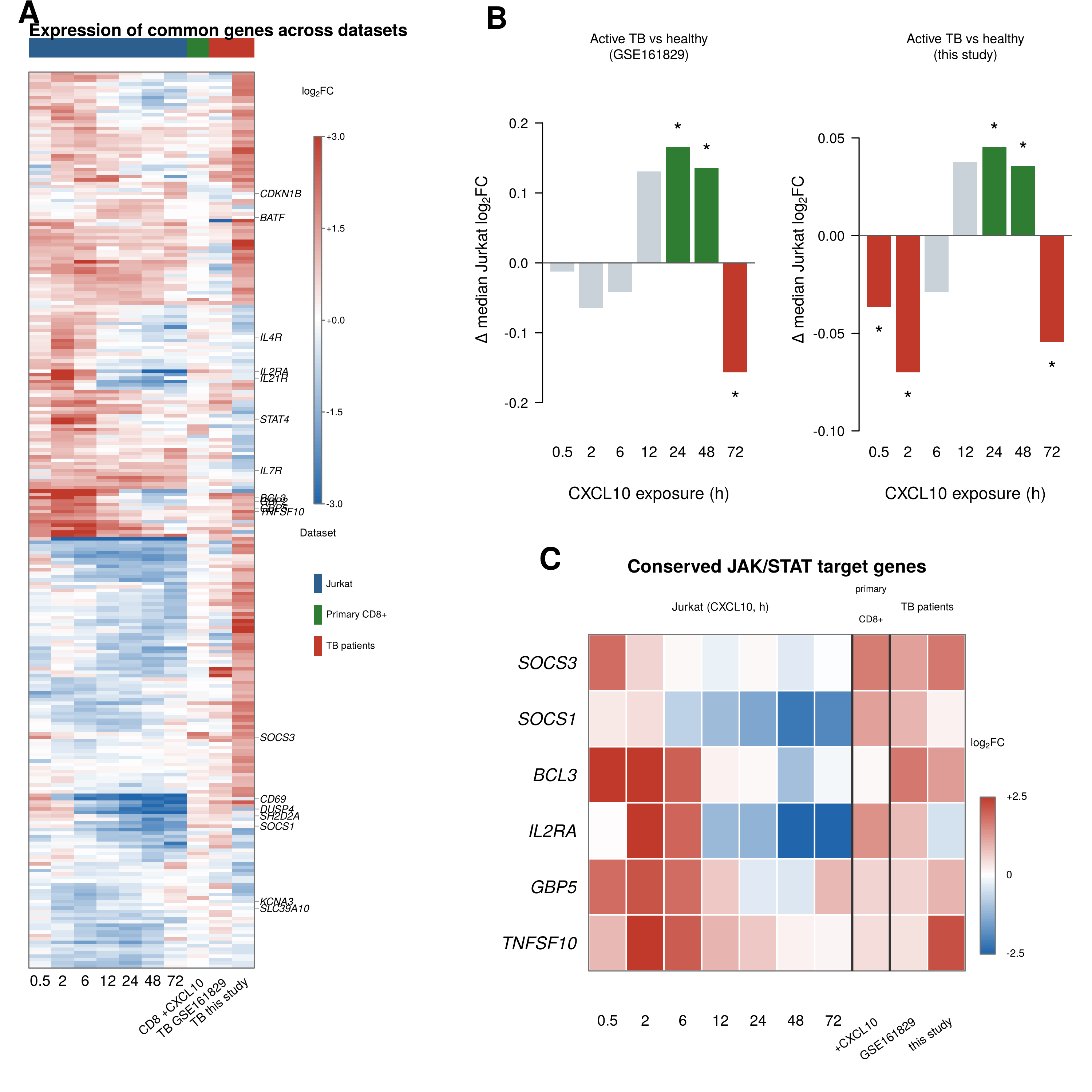
